# A three-dimensional vascular microphysiological platform for modeling direct physical injury, endothelial repair and innate immune responses

**DOI:** 10.64898/2026.12.16.773353

**Authors:** Kelsea A. Sholty, Chris Hammond, Nai-Wen Liang, Sheena C. Kerr, David J. Beebe, Milos Buhavac

## Abstract

Tissue injury triggers coordinated inflammatory and repair responses, yet these processes are difficult to examine simultaneously in human-relevant models. We adapt a dual-lumen vascular microphysiological system to permit direct scalpel injury of a human blood vessel embedded in a three-dimensional collagen matrix, enabling investigation of wound repair and inflammation without exogenous inflammatory stimulation. Within 24 hours after wounding, wound area decreases from a median of 32,667 to 8,853 µm², and circularity increases from 0.6265 to 0.8720, alongside circumferential actin alignment around the wound edge, wound-bed repopulation and Ki67-positive endothelial nuclei concentrated near the wound edge. Primary human neutrophil recruitment and proximal migration increase as the wound response develops, with both greater following overnight versus acute injury, demonstrating an evolving sterile inflammatory response. MAGPIX analysis of media collected separately from the endothelial and neutrophil lumens reveals distinct soluble mediator distributions, including increased IL-8 in the neutrophil lumen following overnight injury compared with unwounded controls and higher Ang-2 in the endothelial lumen following overnight than acute injury. Together, these findings establish a platform for investigating the cellular and soluble mediator responses to physical vascular injury within a controlled three-dimensional human microenvironment, with applications in studies of trauma, surgical wounding and therapeutic development.

## 1. Introduction

The endothelium is far more than a passive barrier, it is a dynamic, injury-responsive tissue that coordinates hemostasis, immune cell trafficking, vascular tone and repair.^1,2^ Vascular injury is a defining feature of trauma, surgical intervention and infection and the ability of the endothelium to repair itself following damage is central to patient outcomes.^2,3^ When physically disrupted, whether by traumatic injury, surgical incision, or infection-related degradation, the endothelium initiates a cascade of events beginning within seconds: release of damage-associated molecular patterns (DAMPs), activation of coagulation, upregulation of adhesion molecules and rapid recruitment of innate immune cells to the wound site.^2,4^ Neutrophils are among the earliest immune cells recruited following tissue injury, where they contribute to the local inflammatory microenvironment through the release of soluble mediators, clearance of damaged cells and regulation of subsequent tissue repair. If any of these events become dysregulated, complications such as systemic inflammation, impaired healing and infection can occur.^2,4^

Despite the clinical and biological importance of physical vascular injury, the tools available to study it in a controlled, human-relevant setting remain limited. Traditional two-dimensional scratch assays, while experimentally accessible, cannot replicate physical damage seen within three-dimensional environments.^5^ Animal models capture the full physiological complexity but differ substantially from humans and pose ethical concerns.^6,7^ Microphysiological systems (MPS), engineered three-dimensional in vitro platforms designed to recapitulate aspects of human tissue architecture and function, have emerged as a powerful platform for studying human vascular biology^6,7^. Vessel-on-chip models have advanced substantially in recent years, enabling study of thrombosis^8^, vascular permeability^9^, leukocyte transmigration^10^ and angiogenesis.^11^ However, existing models have primarily relied on chemical stimulation, such as cytokine treatment, or indirect mechanical approaches to induce endothelial injury, meaning the damage is either non-physical or indirect and lacks the open, mechanically-disrupted vessel wall environment characteristic of traumatic and surgical wounding.^12^ Unlike a scratch assay, the luminal model preserves interactions between cells and the surrounding extracellular matrix, which are known to regulate cellular structure, migration and function. More broadly, none of these approaches simultaneously capture the physical tissue disruption, the immune cell response and the endothelial repair in a single, human-cell-based platform.

Here we describe the development and characterization of a microphysiological wounding model using a luminal biomimetic blood vessel within a three-dimensional collagen matrix. Building on a previously established dual-lumen device platform^13,14^, we incorporated a dedicated access channel to enable controlled scalpel-induced wounding of the endothelial lumen. We demonstrate: (1) reproducible wound induction confirmed by live/dead viability imaging; (2) wound healing through cell migration, Ki67-positive endothelial cell proliferation and cytoskeletal remodeling; and (3) neutrophil migration in response to injury, and cytokine release. Together these data provide the first demonstration of direct physical wounding of a three-dimensional vessel within an MPS platform, enabling characterization of the subsequent repair and inflammatory response in real time. This platform was designed to introduce a physiologically relevant, human-cell based tool to the medical and research community for studying vascular wound healing, innate immunity and infection, with direct relevance to trauma and surgical biology.

## 2. Results

### 2.1. Reproducible wound induction in a three-dimensional vascularized lumen

Endothelial wound healing is a critical process in vascular repair and barrier restoration, and the reported microphysiological system in this manuscript offers a unique platform to study this process in a three-dimensional, physiologically relevant context. Building on a previously established and characterized microphysiological platform, we adapted a PDMS-based dual-lumen device containing a three-dimensional collagen matrix to enable controlled physical vascular injury (**Figure 1**). Both lumens could be lined with HUVECs for wound validation and repair experiments, allowing multiple vessels to be evaluated within a single device. For neutrophil migration experiments, one lumen was seeded with HUVECs to establish a biomimetic blood vessel, while the adjacent lumen remained unseeded for subsequent introduction of primary human neutrophils. A dedicated access channel positioned above each lumen allowed a #11 scalpel blade to be introduced directly into the collagen matrix to physically disrupt the endothelial vessel (Figure 1A). Representative brightfield images demonstrate an intact vessel, partial transverse injury and full-thickness wounding, illustrating the range of physical injuries that can be modeled within this system (Figure 1B). To validate this system we first assessed the ability to induce physical damage to the HUVEC vessel. Cells were stained with calcein AM, propidium iodide and Hoechst 33342 to distinguish live and dead cells at the wound site visualized via Z-stack fluorescent images acquired immediately prior to and following wounding (**Figure 2**). HUVECs formed confluent, circumferentially organized monolayers within the 3D collagen matrix lumens by overnight culture, as confirmed by cobblestone morphology and uniform calcein AM fluorescence prior to wounding (Figure 2A). Introduction of a #11 scalpel through the dedicated access channel produced a well-defined, full-thickness wound perpendicular to the lumen axis (Figure 2B). Immediately following wounding, propidium iodide signal was concentrated at the wound site, confirming cell membrane disruption localized to the injured region, while calcein AM signal was preserved in the remaining intact monolayer (Figure 2C, D).

**Figure 1.**
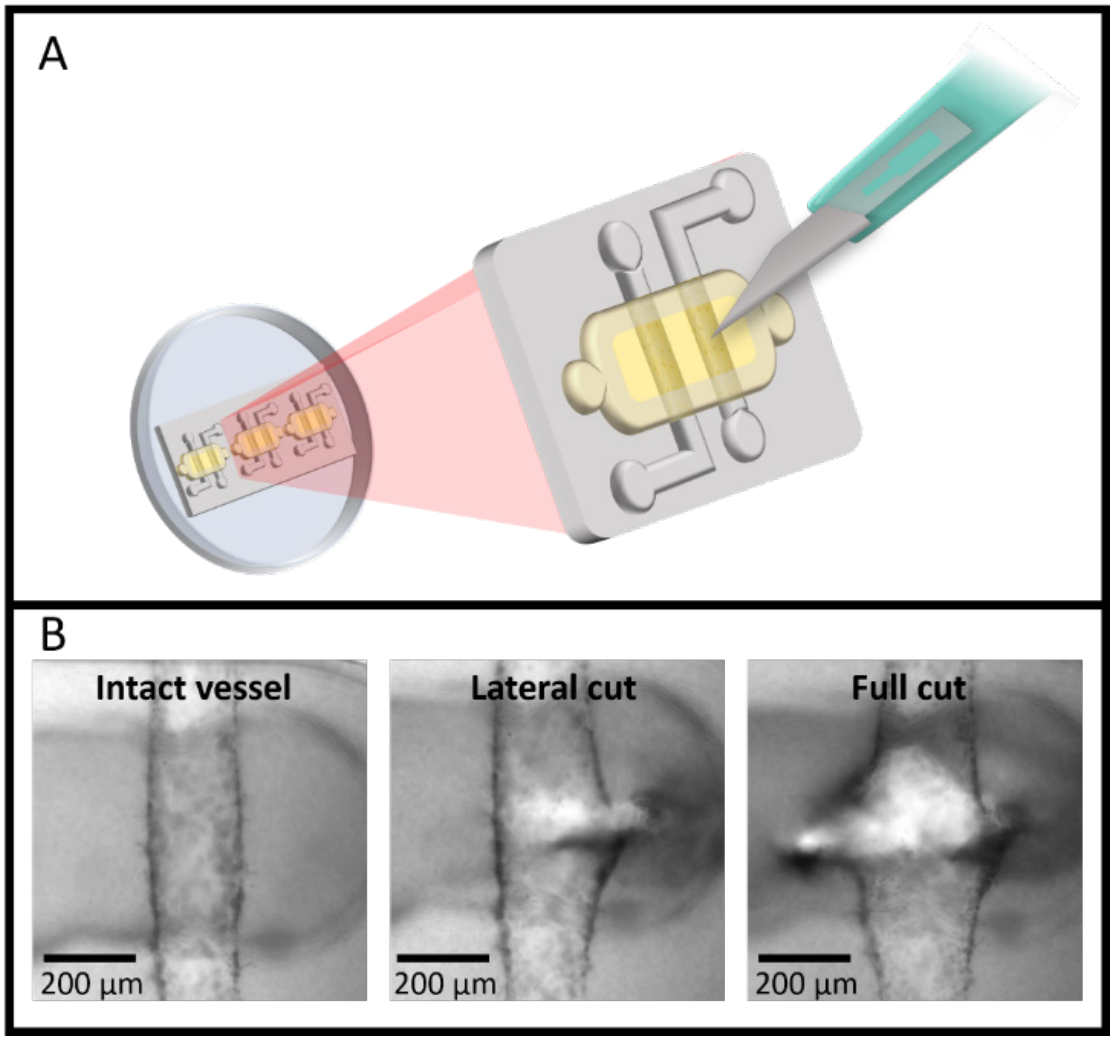
Microphysiological platform for direct physical injury of a biomimetic blood vessel. **(A)** Schematic of the dual-lumen microphysiological device within a three-dimensional collagen matrix. A dedicated access channel positioned above the vessel permits introduction of a #11 scalpel blade for direct physical injury. **(B)** Representative brightfield images of an intact vessel, partial transverse injury and a full-thickness wound. Scale bars, 200 µm.

**Figure 2.**
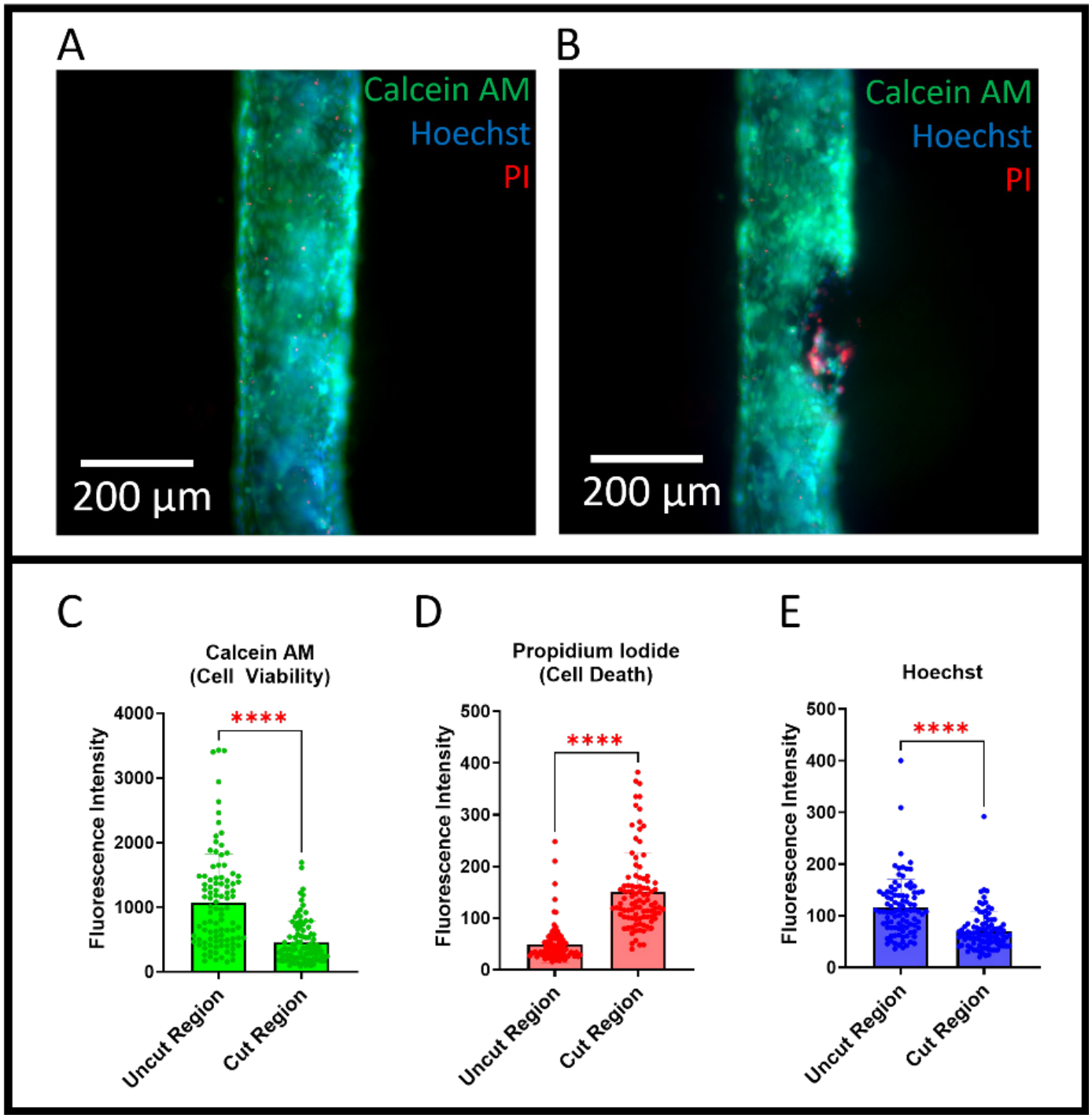
Physical wounding produces localized endothelial membrane damage of the vessel. Representative maximum-intensity projection images of a vessel stained with calcein AM, propidium iodide and Hoechst 33342 **(A)** immediately before and **(B)** immediately after transverse wound induction. Calcein AM identifies viable endothelial cells, propidium iodide identifies cells with compromised plasma membranes and Hoechst identifies nuclei. Following injury, propidium iodide signal was concentrated at the wound site, while calcein AM fluorescence remained present in the surrounding intact endothelium. Quantification of **(C)** calcein AM, **(D)** propidium iodide and **(E)** Hoechst fluorescence intensity within the injured region compared with the adjacent intact region. Scale bars, 200 µm. ****P < 0.0001.

### 2.2 Wound contraction and cytoskeletal remodeling

Phalloidin staining of fixed lumens revealed reorganization of the actin cytoskeleton following endothelial injury (**Figure 3**). Immediately after wounding (0 hr), cells at the wound edge displayed disrupted actin organization (Figure 3A). By 24 hr, prominent actin fibers oriented circumferentially at the wound margin were evident in leading-edge cells (Figure 3B). Wound area and circularity were quantified at 0 hr (n = 62) and 24 hr (n = 54). Quantification demonstrated a significant reduction in wound area from a median of 32,667 µm² at 0 hr to 8,853 µm² at 24 hr (Mann-Whitney test, P < 0.0001) (Figure 3C). In parallel, wound circularity increased from a median of 0.6265 to 0.8720 (where 1 represents a perfect circle) (Mann-Whitney test, P < 0.0001) (Figure 3D), indicating the wound became progressively more rounded during closure. To quantify actin organization relative to the wound boundary, we developed the Circumferential Alignment Index (CAI), which compares individual actin fiber orientations with the local wound tangent. Unlike global alignment measurements, CAI distinguishes circumferential organization from other orientations relative to the wound. Consistent with these changes, the CAI increased from a median of 0.7076 (n = 62) to 0.8290 (n = 53) (where 1 indicates perfectly circumferentially aligned actin fibers) between 0 and 24 hr (Mann-Whitney test, P < 0.0001) (Figure 3E), demonstrating increased circumferential actin alignment at the wound edge during repair.

**Figure 3.**
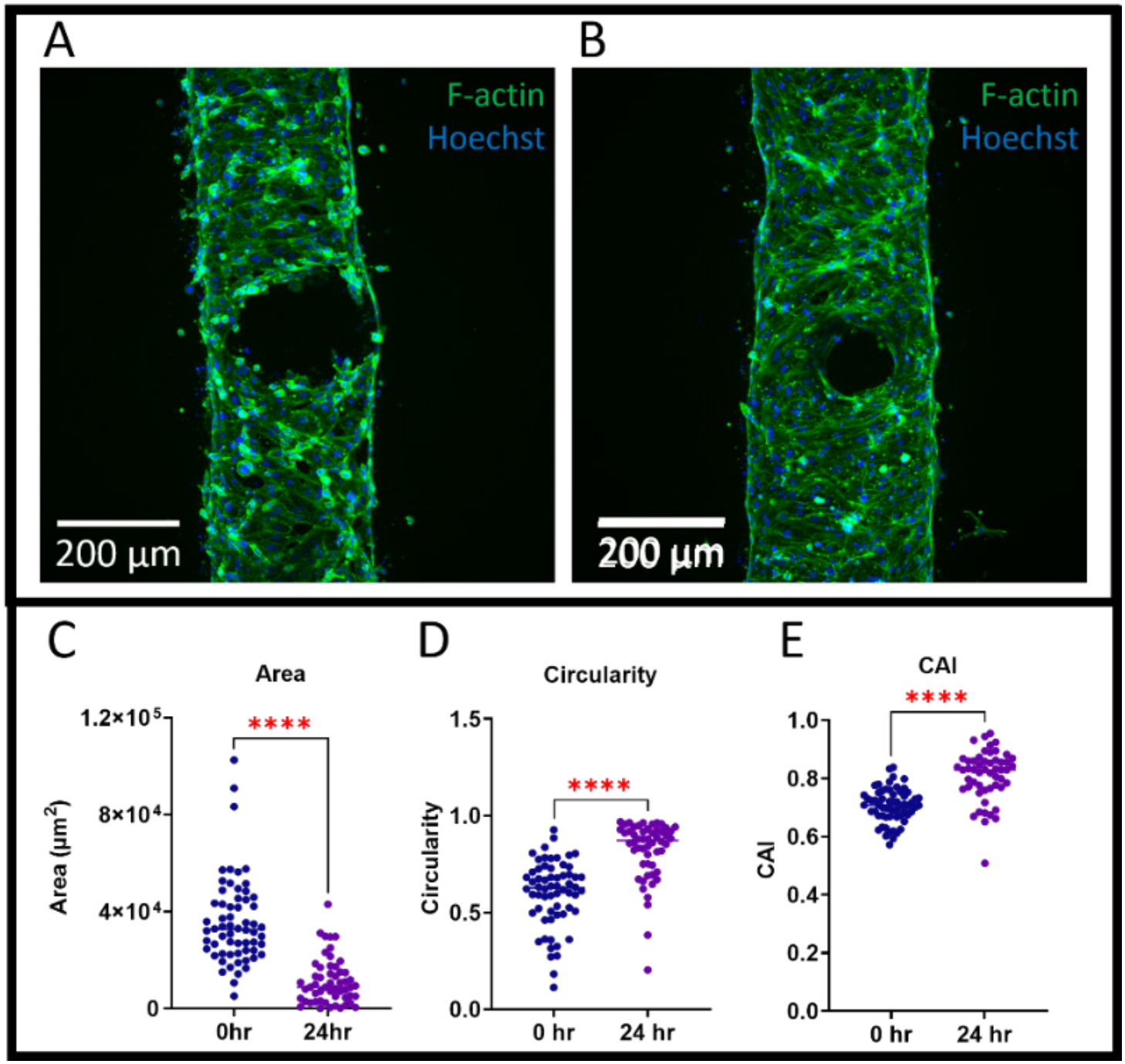
Cytoskeletal rearrangement of wounds at 24 hours. Representative images of fixed vessels showing actin staining **(A)** immediately after injury and **(B)** 24 hours after injury. F-actin was labeled with fluorescent phalloidin, and nuclei were labeled with Hoechst 33342. By 24 hours, the wound area was reduced and actin fibers at the wound margin exhibited increased circumferential organization. Quantification of **(C)** wound area and **(D)** wound circularity (n = 62 at 0 hours and n = 54 at 24 hours for both analyses), and **(E)** the Circumferential Alignment Index (CAI; n = 62 at 0 hours and n = 53 at 24 hours). CAI ranges from 0 to 1, with higher values indicating greater alignment of actin fibers along the wound boundary. Comparisons were performed using the Mann-Whitney test. Scale bars, 200 µm. ****P < 0.0001.

### 2.3 Endothelial repopulation of the wound bed: CellTracker

To assess whether our model can be used to study endothelial repair after wounding, wounded HUVEC vessels were observed at 0 hr and 24 hrs (**Figure 4**). HUVECs were pre-stained with a live cytoplasmic dye (CellTracker) and the nuclear stain Hoechst. The lumen was imaged immediately after wound induction, and the same lumen was imaged 24 hours later (Figure 4A). CellTracker fluorescence within the wound region increased over the 24-hour period, indicating progressive repopulation of the wound bed by endothelial cells (Wilcoxon matched-pairs signed-rank test, P < 0.0001; n = 100 paired wound sites) (Figure 4B). To determine whether changes in fluorescence corresponded to increased cellular occupancy, nuclei within the wound bed were quantified using StarDist. Paired analysis demonstrated a significant increase in the number of nuclei present within the wound region after 24 hours compared with 0 hours (Wilcoxon matched-pairs signed-rank test, P < 0.0001, n = 100 paired wound sites) (Figure 4C).

**Figure 4.**
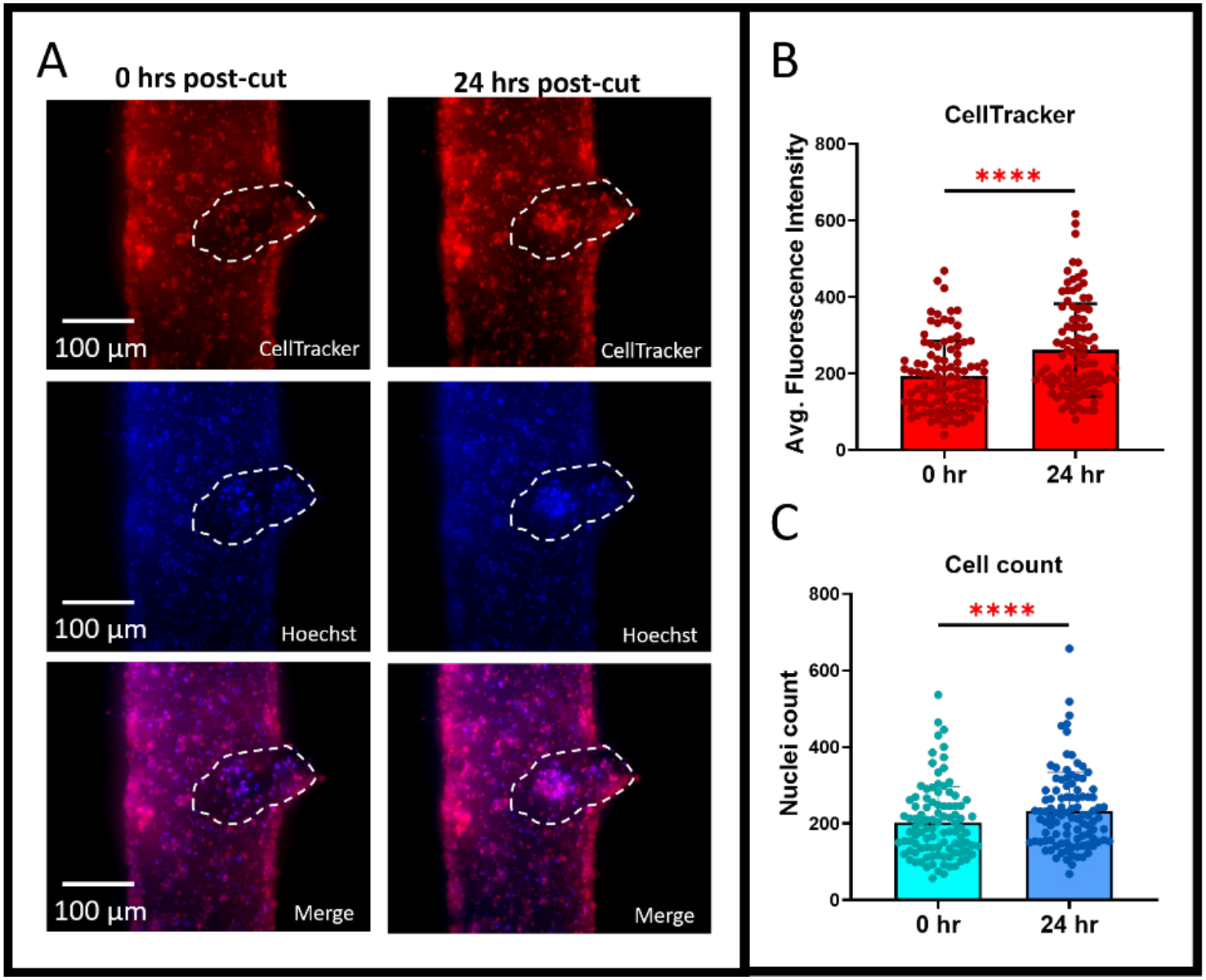
Endothelial cells repopulate the wound region 24 hours after injury. **(A)** Representative maximum-intensity projection images of the same endothelial wound immediately after injury and 24 hours later. Endothelial cells were labeled with the live cytoplasmic dye CellTracker Red CMPTX, and nuclei were labeled with Hoechst 33342. Dashed white outlines indicate the wound region evaluated at 0 and 24 hours post-wounding. **(B)** CellTracker fluorescence intensity within the wound region increased significantly between 0 and 24 hours after wounding. **(C)** The number of Hoechst-positive nuclei within the wound region also increased significantly over the same period. Comparisons were performed using the Wilcoxon matched-pairs signed-rank test with 100 paired wound sites. Scale bars, 100 µm. ****P < 0.0001.

### 2.4 Wound bed proliferation

To determine the spatial distribution of endothelial proliferation following injury, Ki67-positive nuclei were mapped relative to the wound edge (**Figure 5**). Representative images show Ki67-positive nuclei localized adjacent to the wound edge (Figure 5A). Kernel density estimation of all Ki67-positive cells across 64 devices revealed preferential enrichment immediately surrounding the wound, with density progressively decreasing with increasing distance from the wound edge (Figure 5B). Quantification by distance demonstrated the highest proportion of Ki67-positive cells within 50 µm of the wound edge (Figure 5C). The percentage of Ki67-positive cells within 50 µm of the wound edge was not significantly different from those within 50-100 µm (P > 0.9999), but was significantly greater than subsequent distances, 100–150 µm (P = 0.0077), 150– 200 µm (P < 0.0001) and 200–300 µm (P < 0.0001) (Friedman test with Dunn’s multiple-comparisons test). These findings demonstrate that endothelial proliferation is concentrated within approximately 100 µm of the wound edge and declines significantly with increasing distance from the site of injury.

**Figure 5.**
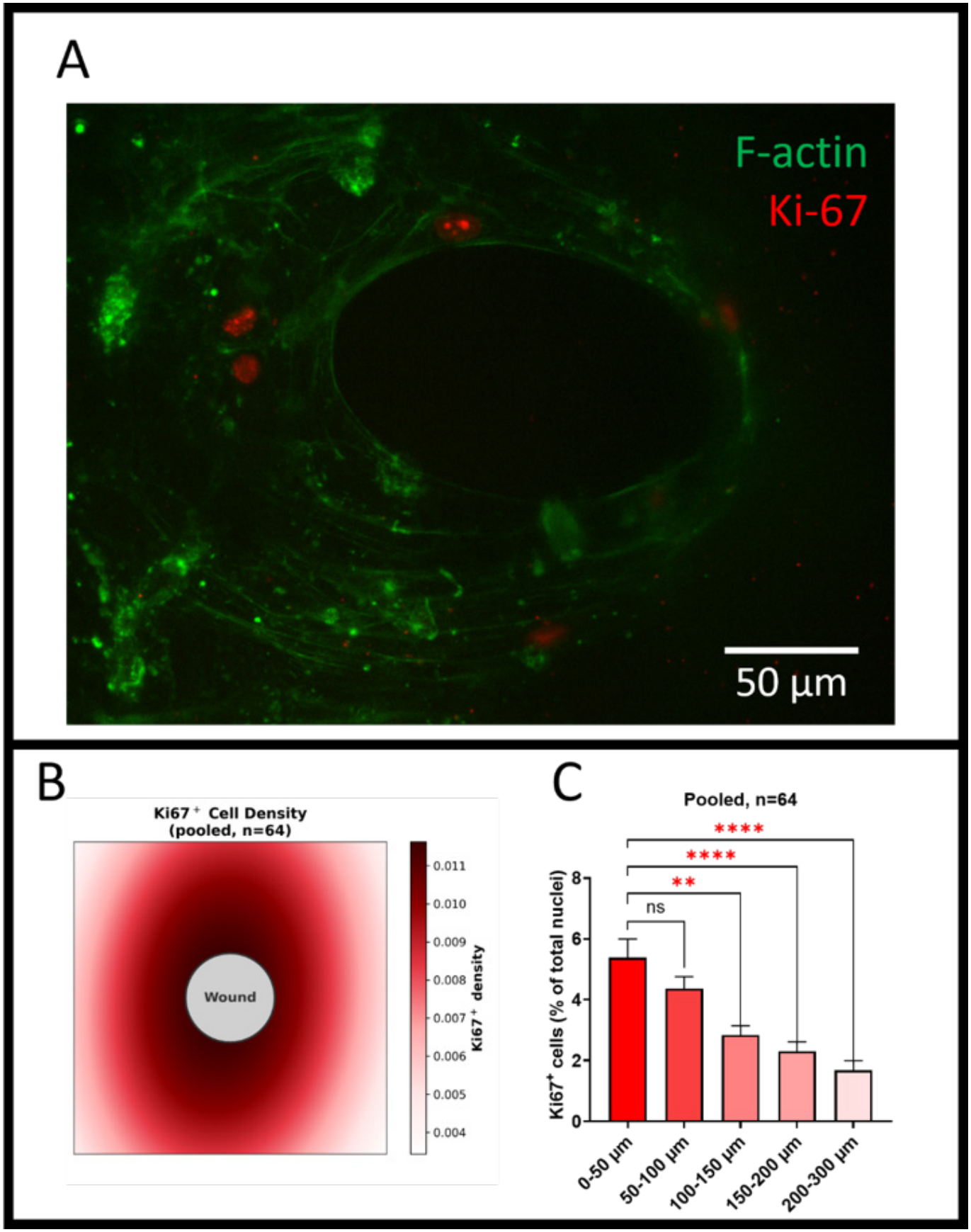
Endothelial proliferation is spatially concentrated near the wound edge. **(A)** Representative fluorescent image showing Ki67-positive nuclei (red) concentrated around the wound bed at 24 hours. **(B)** Pooled kernel density estimation heatmap showing the spatial distribution of Ki67-positive nuclei relative to the normalized wound center across 64 devices from four independent experiments. **(C)** Percentage of Ki67-positive nuclei relative to total Hoechst-positive nuclei at increasing distances from the wound edge. Ki67 positivity was highest within the first 100 µm of the wound and declined with increasing distance. Comparisons were performed using the Friedman test followed by Dunn’s multiple-comparisons test. Data are presented as mean ± SEM. Scale bar, 50 µm. ns, not significant; **P < 0.01; ****P < 0.0001.

### 2.5 Inflammatory response to wounding

To evaluate neutrophil recruitment following vascular injury, primary human neutrophils were introduced into the lumen adjacent to the HUVEC-seeded vessel under three conditions: an uninjured control, a wound generated the night prior to neutrophil addition (overnight wound), and a wound generated 30 minutes prior to neutrophil addition (acute wound). Neutrophils were allowed to migrate for 4 hours before imaging and quantification of total neutrophil counts, directional preference and migration distance (**Figure 6**). Total neutrophil counts were significantly elevated in overnight wound devices compared to both control (P = 0.0008) and acute wound conditions (P = 0.0456), while control and acute wound conditions did not differ significantly (Kruskal-Wallis test with Dunn’s multiple-comparisons correction) (Figure 6A). Within each condition, proximal neutrophil counts, representing cells migrating toward the HUVEC lumen, were significantly greater than distal counts in all three groups (control: P < 0.0001; acute wound: P = 0.0002; overnight wound: P < 0.0001; Mann-Whitney test), demonstrating preferential neutrophil accumulation proximal to the HUVEC-seeded vessel (Figure 6B). Mean proximal migration distance was significantly greater in overnight wound devices compared to acute wound devices (P = 0.0471), with control and acute wound conditions showing comparable migration distances (Figure 6C). Together, these findings demonstrate that vascular wounding promotes preferential neutrophil accumulation near the endothelial vessel, with wounds created the night prior to neutrophil addition eliciting greater neutrophil recruitment and migration than wounds created 30 minutes prior to neutrophil addition.

**Figure 6.**
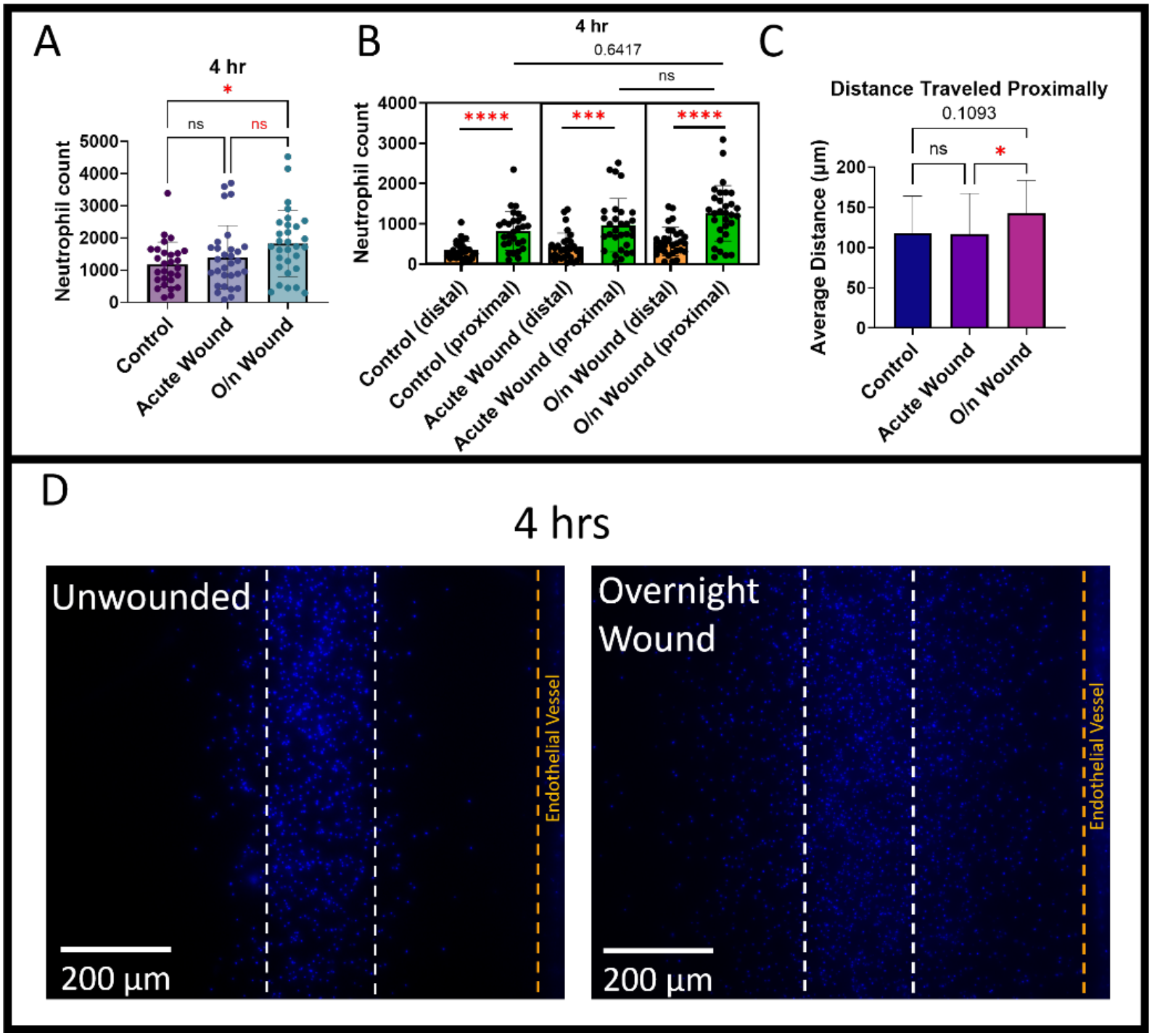
Endothelial vessel injury enhances neutrophil recruitment. Primary human neutrophils were introduced into the lumen adjacent to the biomimetic blood vessel under three conditions: an uninjured control, a wound generated 30 minutes before neutrophil introduction (acute wound) and a wound generated the night prior to neutrophil introduction (overnight wound, O/n). Neutrophils were allowed to migrate for 4 hours before analysis. **(A)** Total number of neutrophils that migrated into the surrounding collagen matrix. Total migration was greater in overnight wound devices than in control and acute wound devices. Comparisons were performed using the Kruskal-Wallis test followed by Dunn’s multiple-comparisons test. **(B)** Numbers of neutrophils located distal or proximal to the blood vessel within each condition. Proximal counts were significantly greater than distal counts under all conditions. Comparisons between proximal and distal regions were performed using the Mann-Whitney test where comparisons between conditions were performed using Kruskal-Wallis test followed by Dunn’s multiple-comparisons test. **(C)** Mean proximal migration distance under each condition. Proximal migration distance was greater in overnight wound devices than in acute wound devices, whereas the control and acute wound groups were comparable. Data in panel C are presented as mean ± SEM. (**D**) Representative fluorescence images of neutrophil migration in an unwounded control and overnight wound device following 4 hours of migration. Neutrophil nuclei were stained with Hoechst 33342 (blue). White dashed lines indicate the boundaries of the neutrophil-seeded lumen, while the orange dashed line indicates the endothelial vessel. Exact P values are shown for selected comparisons. ns, > 0.9999; *P < 0.05; ***P < 0.001; ****P < 0.0001.

### 2.6 Cytokine analysis

Cytokine release following vascular injury reflects the inflammatory state of the endothelium and surrounding tissue, providing a functional complement to cellular migration data. To characterize the inflammatory response associated with wounding, media was collected separately from the HUVEC-seeded lumen, which was either wounded or left intact depending on the experimental condition, and the adjacent non-endothelial lumen containing neutrophils following 4 hours of migration. Media was pooled by condition and compartment prior to storage at -80°C for cytokine analysis (**Figure 7**). Concentrations between the neutrophil and endothelial compartments varied by analyte, with most significantly higher in the neutrophil compartment. In contrast, IL-8, Ang-2 and CXCL1 were significantly higher in the endothelial compartment, while IL-6 and ICAM-1 were not significantly different between compartments (**Figure S2**). The neutrophil-only control, in which the endothelial vessel was omitted, generally showed lower concentrations than either compartment. IL-8 and Ang-2 were produced only minimally in the neutrophil-only condition, whereas the remaining analytes were detectable to varying degrees. For C5a and MMP-9, concentrations in the neutrophil-only control were lower than in the neutrophil compartment but higher than in the endothelial compartment. VEGF-A concentrations in the neutrophil-only control were similar to, but trended lower than, in the neutrophil compartment (p = 0.0538) but higher than in the endothelial compartment, while no significant compartment differences were observed for ICAM-1. Within the neutrophil compartment itself, IL-8 and Ang-2 were significantly increased in the overnight wound condition compared with control. Conversely, within the endothelial compartment itself, C5a showed higher concentrations in both the acute and the overnight wound conditions compared with control, ICAM-1 and VCAM-1 were higher in the overnight wound condition compared with control and MMP-9 was higher in the acute wound condition compared with control, although these comparisons did not reach statistical significance. The only significant difference between acute and overnight wound conditions was observed for Ang-2 in the endothelial compartment, where concentrations were higher in the overnight wound condition. Across analytes, the acute wound condition also showed greater variability in concentrations relative to control than the overnight wound condition (**Figure S3**).

**Figure 7.**
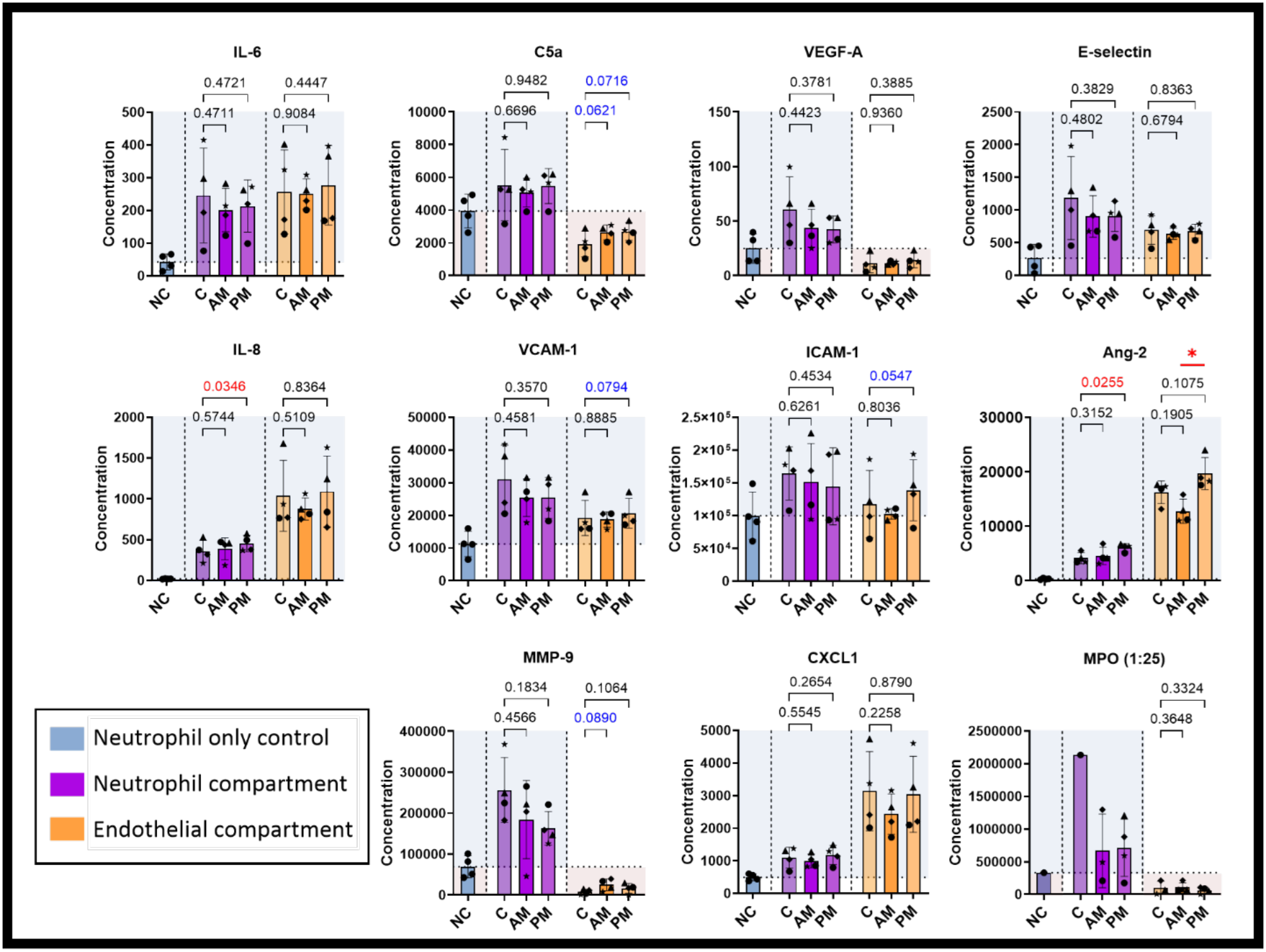
Soluble inflammatory mediator concentrations following endothelial vessel injury. Soluble inflammatory mediator concentrations in the neutrophil and endothelial compartments under control, acute wound (AM) and overnight wound (PM) conditions. Media were collected separately from each compartment from 4 separate donor experiments and analyzed by MAGPIX. Horizontal lines indicate the mean concentration measured in the neutrophil-only control (NC, n = 4), with blue- and red-shaded regions indicating concentrations above and below the NC mean, respectively. Within each compartment, control was compared with acute and overnight wound conditions using uncorrected Fisher’s pairwise comparisons with samples matched by experimental date. Acute and overnight wound conditions were compared using two-tailed paired t-tests with samples matched by experimental date. Exact P values are shown for selected comparisons. ns, > 0.9999; *P < 0.05; ***P < 0.001; ****P < 0.0001.

## 3. Conclusion

We developed a human-cell-based microphysiological platform with a dedicated access channel that allows direct scalpel injury of a small venule-sized blood vessel within a three-dimensional collagen matrix. This approach distinguishes our model from conventional two-dimensional scratch assays by allowing direct physical injury within a three-dimensional vascular structure, rather than relying on chemical stimulation to induce endothelial damage. Following injury, the platform demonstrated several features of vascular repair, including cytoskeletal remodeling and wound-bed repopulation accompanied by local endothelial proliferation. Physical injury also elicited a neutrophil response without the addition of exogenous inflammatory stimuli. The ability to study these processes within a single experimental system provides an opportunity to investigate the relationship between vascular injury, endothelial repair and sterile inflammation.

The endothelial response to physical injury was characterized by changes in wound geometry, cytoskeletal organization and cellular repopulation. Endothelial wound healing involves coordinated cytoskeletal remodeling, migration and proliferation that contribute to wound closure rather than simple passive filling of the wound space.^2,3,15–17^ The reduction in wound area and increased circularity at 24 hours were accompanied by greater circumferential alignment of actin fibers at the wound margin. The Circumferential Alignment Index (CAI), developed to quantify actin alignment relative to the wound boundary, provided a wound-specific measure of this organization. Together, these findings suggest that cytoskeletal remodeling contributes to wound contraction, although the underlying mechanisms and whether endothelial barrier function is restored were not directly assessed in this study. Increased CellTracker fluorescence and nuclear counts within the original wound boundaries further demonstrated endothelial repopulation of the injured region. Interestingly, Ki67 expression was concentrated within approximately 100 µm of the wound edge. This spatial pattern is consistent with proposed models of endothelial wound healing in which cells at the leading edge primarily adopt a migratory phenotype characterized by actin remodeling and protrusive activity, while proliferation within cells positioned behind the leading edge replenishes the advancing endothelial population and supports restoration of cell density.^16,17^ Although distinct leader and follower cell populations were not directly identified, these findings support a coordinated endothelial repair response involving cytoskeletal remodeling, wound-bed repopulation and local proliferation. The platform provides an opportunity to investigate the respective contributions of these cell populations to vascular repair within a three-dimensional environment.

One of the more interesting findings was the difference in neutrophil recruitment between acute and overnight wounds. Although neutrophils preferentially migrated toward the endothelial vessel under all experimental conditions, total recruitment was significantly greater in devices wounded the night before neutrophil introduction. Acute injury, in contrast, did not significantly increase recruitment relative to unwounded controls. Neutrophils also migrated significantly farther toward the endothelial vessel in overnight wounds compared with acute wounds. These findings suggest that the ability of the injured vessel to increase neutrophil recruitment changes over time. The persistence of this response despite washing of the endothelial lumen before neutrophil introduction suggests that multiple inflammatory mechanisms contribute to neutrophil recruitment. Potential contributors include endothelial-derived chemokines released following injury, damage-associated molecular patterns (DAMPs) from injured cells and extracellular matrix-derived proteins generated during tissue remodeling.^18,19^ The relative contribution of each of these mechanisms remains unknown. The ability to independently control the timing of vascular injury and immune cell introduction provides an opportunity to investigate how the local inflammatory environment evolves following physical injury.

MAGPIX analysis showed differences in analyte concentrations between the neutrophil and endothelial compartments, allowing us to examine their distribution within the model. Adding an endothelial vessel resulted in concentrations both above and below neutrophil-only control levels, depending on the analyte and the compartment sampled. For MMP-9, MPO, C5a and VEGF-A concentrations shifted above the neutrophil-only control levels on the neutrophil side and below the control levels on the endothelial side. MMP-9 and MPO are stored and released by activated neutrophils,^20^ while neutrophils can locally generate C5a through processing of C5,^21^ providing a potential explanation for these distributions. In contrast, CXCL1, IL-8 and Ang-2 concentrations were highest on the endothelial side when an endothelial vessel was present. Concentrations in the neutrophil compartment were also higher than in the neutrophil-only control, particularly for IL-8 and Ang-2, which were minimally detected without the vessel. IL-8 and CXCL1 are potent neutrophil chemoattractants,^22^ and their higher concentrations near the endothelial vessel suggest positive gradients that could contribute to directional migration toward the vessel. Together, these findings show that the presence of an endothelial vessel influences both the concentrations and compartmental distribution of inflammatory mediators within the model.

Beyond the differences between compartments, physical wounding also altered the inflammatory environment, with significant changes in IL-8 and Ang-2 concentrations. Ang-2 has roles in both vascular remodeling and neutrophil recruitment, providing a link between the repair and inflammatory responses in this model.^23–25^ On the endothelial side, Ang-2 concentrations were significantly higher in overnight than acute wounds, a pattern consistent with the endothelial proliferation and wound contraction observed over the same period. Ang-2 also promotes neutrophil migration and enhances IL-8-mediated chemotaxis.^25^ Both Ang-2 and IL-8 were significantly higher in overnight wounds compared with unwounded control within the neutrophil compartment. Given the established roles of IL-8 and Ang-2 in neutrophil migration, these increases could contribute to the greater recruitment observed in overnight wounds.^22,25^ Together, these findings suggest that vascular repair is accompanied by changes in inflammatory signaling that may contribute to neutrophil recruitment as the wound progresses.

Interpretation of these compartmental differences should also consider the physical structure of the model. Physical disruption of the endothelial lumen creates an opening through which soluble factors could diffuse, potentially influencing measured analyte concentrations. However, wounded lumens could be flushed immediately following injury without loss of luminal integrity, suggesting that the surrounding collagen helps maintain the luminal structure. Distinct analyte distributions were also maintained following injury, suggesting that exchange across the wound did not eliminate compartmentalization. Cell loading was standardized across experiments, although the endothelial and neutrophil compartments contained different numbers of cells. These differences could influence measured concentrations, but the compartment with higher concentrations varied by analyte, suggesting that cell number alone does not explain the observed distributions. The relative contributions of endothelial cells and neutrophils to each mediator were not directly determined. Despite these limitations, the model maintained distinct inflammatory environments following physical injury. Several mediators detected in this model, including IL-8, CXCL1, C5a, MPO and ICAM-1, have established roles in neutrophil recruitment and responses following sterile tissue injury.^22,26,27^ Together, these findings support the biological relevance of the platform and its ability to examine the compartmental distribution of inflammatory mediators alongside endothelial injury, repair and neutrophil recruitment.

The greater neutrophil recruitment in overnight wounds suggests that changes in the wound environment before neutrophil introduction may influence this response. Enzymatic remodeling of the surrounding matrix following injury facilitates neutrophil migration and is one possible contributor.^28,29^ MMP-9 tended to be higher in acute wounds on the endothelial side, although these differences were not statistically significant. This may reflect an early response to injury, while matrix remodeling may have progressed in overnight wounds, potentially facilitating greater migration. However, the contribution of MMP-9 to remodeling before neutrophil introduction remains unclear.

The compartmental measurements also highlight how the location of soluble inflammatory mediators may reflect directed release and local processing. VCAM-1 was significantly higher in the neutrophil compartment, while ICAM-1 showed a trend in the same direction. Activated HUVECs preferentially release soluble ICAM-1 from their basolateral surface, which in this model faces the surrounding collagen and neutrophil compartment.^30^ This could favor accumulation away from the endothelial lumen where media was collected. Higher MMP-9 concentrations in the neutrophil compartment could contribute to local shedding of ICAM-1 present on activated neutrophils, providing an additional source on that side.^30–32^ At the same time, endothelial uptake of soluble proteins could contribute to the lower concentrations near the endothelial lumen, although uptake of soluble ICAM-1 and VCAM-1 was not directly assessed in this study. These mechanisms illustrate how soluble concentrations may differ between compartments within a three-dimensional multicellular microenvironment.

The opposing distributions of C5a and IL-8/CXCL1 raise a further question about how these signals act together to influence migration. C5a was significantly higher in the neutrophil compartment, whereas IL-8 and CXCL1 were higher in the endothelial compartment. Activated neutrophils can process C5 to generate C5a, potentially contributing to its accumulation near the neutrophils.^21^ This distribution suggests a possible negative C5a gradient, with concentrations decreasing toward the endothelial vessel in the direction of observed migration. High local C5a concentrations can lead to receptor downregulation and desensitization.^33,34^ We therefore hypothesize that reduced C5a responsiveness near the neutrophil compartment could act alongside endothelial-directed IL-8/CXCL1 signals to favor migration toward the vessel. C5a may also participate in the response to injury itself: on the endothelial side, concentrations trended higher in both wounded conditions compared with control. This could reflect complement involvement in the response to damaged and dying cells.^35^

From a translational perspective, the ability to physically disrupt a human blood vessel within a three-dimensional collagen matrix provides a means of studying the local vascular response to traumatic and surgical injury. Clinically, injury involves multiple processes that occur simultaneously, making it difficult to isolate their individual contributions. The ability to introduce additional components independently allows different aspects of the response to injury to be investigated. Incorporation of platelets, coagulation factors and physiological flow could extend the model to studies of hemostasis and trauma-induced coagulopathy, while the addition of other immune and supporting cell populations or microorganisms could facilitate investigation of inflammatory resolution and wound infection. Such modifications may allow evaluation of therapeutic interventions and their effects on both vascular repair and inflammation.

Several limitations of the current model should be considered. The endothelial lumen was generated using HUVECs and therefore may not fully reproduce the phenotypic characteristics of adult or organ-specific microvascular endothelium. Furthermore, neutrophils were introduced into an adjacent lumen, allowing evaluation of interstitial migration but not the preceding steps of leukocyte adhesion and transendothelial migration. Finally, soluble mediator measurements were obtained from four independent donor experiments, and additional experiments may provide further insight into the observed trends and further support the observed findings.

In conclusion, we developed a human-cell-based microphysiological platform that permits direct physical vascular injury and subsequent evaluation of endothelial repair and innate immune responses within a three-dimensional extracellular matrix. Unlike many vascular microphysiological systems, which rely on cytokine treatment or other indirect methods to activate the endothelium^12^, this system uses physical injury itself to initiate endothelial repair and inflammation. The access channel enables direct physical injury while maintaining compatibility with live imaging, fixed staining and media collection. The model reproduces several key features of vascular wound repair and demonstrates that neutrophil recruitment changes over time following injury. The ability to independently manipulate the vascular and immune compartments provides a foundation for mechanistic studies of vascular injury, inflammation and repair, with potential applications in trauma, surgical biology and therapeutic development.

## 4. Experimental Section/Methods

### Cell Culture

Human umbilical vein endothelial cells (HUVECs) were obtained from Lonza (C-2519A). Cells were seeded in T75 culture flasks and maintained in Microvascular Endothelial Cell Growth Medium-2 BulletKit (EGM-2MV; Lonza CC-3202) for calcein AM/propidium iodide experiments. To minimize potential effects of exogenous growth factors on endothelial repair and neutrophil responses, Endothelial Cell Growth Medium MV (ECM MV; PromoCell, C-22020) was used for all subsequent experiments. HUVECs were used between passages 4 and 6 for all experiments. Prior to device loading, cells were resuspended at a concentration of 20,000-25,000 cells per µL.

### Microphysiological Device Fabrication and Wound Induction

Devices were fabricated using soft lithography as previously described.^36^ Polydimethylsiloxane (PDMS) molds were assembled onto glass-bottom MatTek dishes with integrated removable rods to generate six double-lumen devices per dish and an additional access channel positioned above each lumen to facilitate wound induction (Figure 1A). A collagen matrix was prepared by combining 10x PBS, NaOH, fibronectin, EGM-2MV and rat tail collagen to a final collagen concentration of 3 mg mL^-1^ (pH 7.2–7.4). The collagen solution was dispensed into the devices and allowed to polymerize at room temperature for 45 minutes. For calcein AM/propidium iodide experiments, collagen was prepared using EGM-2MV. For all subsequent experiments, a modified EGM-2MV lacking hFGF-B, VEGF, R3-IGF-1, ascorbic acid and GA-1000, was used to minimize the potential effects of exogenous growth factors on endothelial repair and neutrophil responses. Following polymerization, the PDMS rods were removed and the lumens were flushed with medium. Both lumens for endothelial repair experiments, or one lumen for neutrophil migration experiments were seeded with 2.5 µL of HUVEC suspension (20,000-25,000 cells per µL) and incubated for 10-15 minutes at 37 °C. Devices were rotated through two inversions on each side to promote circumferential endothelial attachment. The lumens were then aspirated, flushed with fresh medium and incubated overnight at 37 °C, with medium replaced the following morning. To induce endothelial injury, a #11 scalpel blade was introduced through the access channel, enabling precise physical disruption of the endothelial lumen (Figure 1B). Transverse cuts, oriented perpendicular to the vessel axis, were used for wound confirmation and endothelial healing studies, whereas longitudinal cuts, oriented parallel to the vessel axis, were used for neutrophil migration experiments.

### Wound Confirmation: Calcein AM/Propidium Iodide Staining

To confirm endothelial injury and assess cell viability following physical wounding, a live/dead staining assay was performed using calcein AM and propidium iodide. Calcein AM was used to identify viable cells, whereas propidium iodide was used to identify damaged cells with compromised plasma membranes. Following overnight incubation of the HUVEC lumens, cells were stained with calcein AM (3:1000), propidium iodide (3:1000) and Hoechst 33342 (2:1000) in EGM-2MV for 30 minutes at 37 °C, followed by three washes with EGM-2MV. Brightfield and fluorescence Z-stack images were acquired using a Nikon Ti-E microscope using a 4x objective at 20 µm intervals to capture the full depth of the vessel. Images were acquired immediately before and immediately after wound induction. Maximum-intensity projections were generated from fluorescence Z-stacks using ImageJ. For pre-wound images, a region of interest (ROI) encompassing the endothelial lumen was manually defined, and mean fluorescence intensity was measured for the calcein AM, propidium iodide and Hoechst channels. For post-wound images, separate ROIs were manually drawn to encompass both the wound region and the adjacent intact endothelium, and mean fluorescence intensity was quantified for both ROIs. Lumens that were not sufficiently confluent or exhibited substantial endothelial cell death prior to wounding were excluded from analysis.

### Wound Contraction and Cytoskeletal Remodeling: Phalloidin Staining

To assess cytoskeletal remodeling and wound contraction, devices were fixed at 0 or 24 hours post-wounding in 4% paraformaldehyde for 15 minutes at room temperature. Devices were washed with PBS, permeabilized with 0.2% Triton X-100 and stained with Alexa Fluor 488-conjugated phalloidin (1:200) and Hoechst (1:300) nuclear stain. Fluorescence Z-stack images were acquired using a Nikon Yokogawa W1 spinning disk confocal microscope with a 10x objective at 10-µm intervals. Maximum-intensity projections were generated in ImageJ. Regions of interest (ROIs) were manually drawn to encompass the wound bed at both 0 and 24 hours post-wounding, and wound area and circularity were quantified to assess wound contraction over time. Cytoskeletal organization at the wound edge was evaluated qualitatively by fluorescence imaging and quantitatively using the Circumferential Alignment Index (CAI). An additional elliptical ROI was drawn around the wound edge to isolate the wound boundary zone, excluding the remainder of the lumen. Local actin fiber orientation was computed using the OrientationJ Vector Field plugin in ImageJ (tensor sigma = 2.0 pixels, Gaussian gradient, vector grid = 10 pixels). CAI was calculated from the resulting vector field using a custom Python script, in which each vector was compared to the tangent of the wound ellipse at the nearest boundary point. CAI was defined as cos²(δ), where δ is the acute angular difference between the fiber orientation vector and the local wound tangent, ranging from 0 (perpendicular orientation) to 1 (perfectly circumferential alignment). Angle calculations incorporated a negated Y-axis correction and a 90° offset to account for ImageJ coordinate conventions. Analysis was restricted to the innermost 40% of the wound-edge zone, and vectors with coherency below 0.05 were excluded to retain only regions with reliably detectable fiber orientation. A single CAI score per image was computed as the coherency-weighted mean across all retained vectors. Injury sites in which the wound bed was completely restored and therefore could no longer be identified at 24 hours were excluded from quantitative wound area, circularity and CAI analyses (n = 7). Devices with insufficient vectors within the wound-edge zone after filtering were excluded from CAI analysis (n = 1).

### Endothelial repopulation of the wound bed

*CellTracker*: To evaluate endothelial responses 24 hours after wound induction, HUVECs were stained with CellTracker Red CMPTX (10 mM stock; 0.5:1000; Invitrogen) and Hoechst (2:1000) prior to wound induction, followed by three washes with ECM-MV. CellTracker Red CMPTX was used as a live cytoplasmic stain to enable visualization of endothelial cells over time, while Hoechst 33342 was used to identify and quantify cell nuclei. Lumens were evaluated prior to wounding to ensure endothelial confluency and appropriate luminal morphology; lumens that did not meet these criteria were not wounded and were excluded from analysis. Following wound induction, lumens were flushed and washed once in the evening and again the following morning before 24-hour imaging. Brightfield and fluorescence Z-stack images were acquired using a Zeiss Axio Observer immediately after wounding (0 hours) and 24 hours post-wounding using a 10x objective at 10-µm intervals. Maximum-intensity projections were generated from fluorescence Z-stacks using ImageJ. Separate ROIs were defined to encompass both the wound and the adjacent intact endothelium. An ellipse was manually drawn to define the wound region based on the physical damage observed immediately after wounding. The same ellipse was overlaid on the corresponding 24-hour image to ensure analysis of the same region over time. Relative fluorescence intensity within the wound region and total cell counts were quantified at 0 and 24 hours post-wounding within the same lumen to directly compare endothelial localization and cell number over time. Following wounding, lumens were excluded from analysis if a paired timepoint image was unavailable (n = 5) or if the wound region could not be reliably identified for analysis (n = 5).

### Wound Bed Proliferation: Ki67

To evaluate endothelial proliferative responses following injury, devices were fixed 24 hours post-wounding in 4% paraformaldehyde for 15 minutes at room temperature and permeabilized with 0.2% Triton X-100 as previously described. Prior to antibody staining, devices were blocked overnight at 4 °C in blocking buffer consisting of 3% bovine serum albumin (BSA), 5% human serum, 0.1 M glycine and 0.1% PBST. Devices were then incubated overnight at 4 °C with anti-Ki67 primary antibody (Cell Signaling Technology, Cat. No. 9449S; 275 µg ml^-1^ stock, 1:200) in staining buffer (3% BSA in 0.1% PBST), followed by an overnight wash in 0.1% PBST. Samples were subsequently incubated with goat anti-mouse fluorescent secondary antibody 647 (1:200), Hoechst 33342 (1:300) and Alexa Fluor 488-conjugated phalloidin (1:200) and washed in PBST for a minimum of 24 hrs prior to imaging. Fluorescence Z-stack images were acquired using a Nikon Yokogawa W1 spinning disk confocal microscope at a 20x objective in 10-µm increments. Maximum-intensity projections were generated in ImageJ. Ki67-positive nuclei were identified by immunofluorescence. Following background subtraction and thresholding of the Ki67 channel, positive nuclei were detected using the Analyze Particles function in ImageJ (size threshold: 30 µm² minimum). Total Hoechst-positive nuclei were detected using the StarDist plugin (percentile range 1.0–99.9; probability threshold 0.4; non-maximum suppression threshold 0.4). For spatial visualization, Ki67-positive nucleus coordinates were normalized to the wound center and orientation-corrected for left/right wound position. Kernel density estimation (KDE; bandwidth = 0.6) was applied to generate a pooled heatmap across all experiments (n = 64). For quantitative spatial analysis, the wound boundary was defined by fitting an ellipse to the manually drawn wound region of interest (ROI), and the shortest distance from each Ki67-positive nucleus to the wound edge was calculated using a custom Python script. Cells were grouped into distance bins (0–50, 50–100, 100–150, 150–200 and 200–300 µm from the wound edge). Ki67+ fraction per bin was expressed as the percentage of total Hoechst-positive nuclei within that bin. Six devices from the first experimental week were excluded from analysis due to absent Ki67 signal, resulting in a final analyzed cohort of n = 64 devices across 4 independent experiments.

### Primary Human Neutrophil Isolation

For neutrophil migration experiments, primary human neutrophils were isolated from peripheral blood samples of four healthy donors collected under an Institutional Review Board-approved protocol at the University of Wisconsin–Madison (IRB #2020-1623). Informed consent was obtained from all participants. Whole blood was collected into EDTA tubes and processed within 1 hour of collection. Neutrophil isolation was performed by negative selection using the EasySep Direct Human Neutrophil Isolation Kit (STEMCELL Technologies; Cat. No. 19166) according to the manufacturer’s instructions. Following isolation, neutrophils were resuspended in ECM-MV containing Hoechst 33342 (0.0002 mg mL^-1^) to a concentration of 8,000 cells per µL. A total of 32,000 neutrophils (4 µL) were introduced into the lumen adjacent to the HUVEC-seeded vessel of each device. Neutrophil-only control devices lacking endothelial cells were included in migration experiments.

### Inflammatory Response to Wounding: Neutrophil Migration

For neutrophil migration and cytokine analysis, three experimental conditions were evaluated: an uninjured control, a wound generated the night prior to neutrophil introduction (approximately 24 hours) and a wound generated at least 30 minutes prior to neutrophil introduction. For wounds generated the night prior, lumens were washed three times with ECM-MV immediately after wounding as well as the following morning prior to neutrophil addition. Primary human neutrophils were introduced into the adjacent unseeded lumen at the same time in all three conditions and allowed to migrate for 4 hours before imaging. Brightfield and fluorescence Z-stack images were acquired using a Zeiss Axio Observer 7 microscope with a 5x objective at 20-µm intervals to capture the full device 4 hours after neutrophil introduction. Brightfield and fluorescent channels were split and z-projections generated using minimum and maximum intensity for each respective channel. Lumens were outlined and saved as regions of interest (ROIs). For fluorescent channels, background was subtracted using a rolling ball radius of 50 and a Gaussian blur applied (sigma = 1). Individual neutrophil ROIs were generated from the blue channel using StarDist (percentile range 1-99.89; probability threshold 0.4; non-maximum suppression threshold 0.4). ROIs falling within either lumen were excluded, retaining only neutrophils that had migrated into the collagen matrix. Neutrophils were classified as proximal or distal based on their location relative to the neutrophil-seeded lumen and endothelial vessel. Migration distance was measured from the boundary of the neutrophil-seeded lumen. These measurements were used to quantify the number of migrating neutrophils and distance traveled. All measurements were plotted using GraphPad Prism. Media was collected immediately following imaging for cytokine analysis.

### Cytokine Analysis

After imaging neutrophil migration at 4 hours, media were collected separately from the two lumens. The endothelial compartment refers to the HUVEC-lined lumen, while the neutrophil compartment refers to the adjacent lumen into which neutrophils were introduced. Samples were pooled according to the lumen collected from and centrifuged at 1,400 rpm for 10 minutes to remove cellular debris. Supernatants were collected and stored at −80°C until analysis by multiplex ELISA. A custom panel of analytes (TNF-α, IL-6, vWF-A2, C5a, VEGF-A, E-selectin, IL-8, MPO, soluble ICAM-1, soluble VCAM-1, Ang-2, MMP-9, CXCL1) were measured from lumen supernatants via multiplex ELISA (Luminex, R&D Systems), according to the manufacturer’s protocol. Supernatant samples were diluted 10× for measurement of all analytes except MPO, which was measured at 25× dilution. Some MPO concentrations remained above the upper limit of the standard curve and were therefore extrapolated beyond the standard range. TNF-α and vWF-A2 results were omitted due to some of the sample concentrations being out of standard curve range.

### Statistical Analysis

Statistical analyses were performed using GraphPad Prism. Nonparametric tests were used throughout the imaging-based analyses. Comparisons between two independent groups as well as distal versus proximal neutrophil counts within the same condition, were performed using the Mann-Whitney test. Paired comparisons between two matched time points (0 and 24 hours post-wounding), where each device contributed measurements at both time points, were performed using the Wilcoxon matched-pairs signed-rank test. Comparisons among three or more independent groups were performed using the Kruskal-Wallis test followed by Dunn’s multiple comparisons correction. Repeated measures data with matched observations across multiple distance bins were analyzed using the Friedman test followed by Dunn’s multiple comparisons correction. Statistical significance was set at P < 0.05. Wound area, circularity and CAI data are presented as median values. Neutrophil migration distance and Ki67-positive spatial data are presented as mean ± SEM. Sample sizes (n) refer to the number of individual devices unless otherwise specified, with each device treated as an independent experimental replicate. For MAGPIX protein analysis, concentrations within the neutrophil and endothelial compartments were first pooled across four experimental dates, resulting in 12 samples per compartment, and compared using the Mann-Whitney test. Next, the neutrophil-only control, pooled across four experiments (n = 4), was compared separately with either the neutrophil or endothelial compartment using the Mann-Whitney test. To evaluate within-compartment changes, control was compared to acute wound and overnight wound conditions separately within the neutrophil and endothelial compartments using uncorrected Fisher’s pairwise comparisons with samples matched by experimental date. Acute and overnight wound conditions were compared separately using a two-tailed paired t-test, with samples matched by experimental date.

## Acknowledgements

The authors thank the healthy blood donors who contributed to this study and acknowledge the University of Wisconsin Optical Imaging Core (UWOIC) for access to microscopy instrumentation and technical support.

## Data Availability Statement

The data that support the findings of this study are available from the corresponding author upon reasonable request.

## References

1. Singer AJ, Clark RAF. Cutaneous Wound Healing. New England Journal of Medicine. 1999;341(10):738–746. doi:10.1056/NEJM199909023411006

2. Peña OA, Martin P. Cellular and molecular mechanisms of skin wound healing. Nat Rev Mol Cell Biol. 2024;25(8):599–616. doi:10.1038/s41580-024-00715-1

3. Sorg H, Sorg CGG. Skin Wound Healing: Of Players, Patterns, and Processes. Eur Surg Res. 2022;64(2):141–157. doi:10.1159/000528271

4. Cioce A, Cavani A, Cattani C, Scopelliti F. Role of the Skin Immune System in Wound Healing. Cells. 2024;13(7):624. doi:10.3390/cells13070624

5. Jonkman JEN, Cathcart JA, Xu F, et al. An introduction to the wound healing assay using live-cell microscopy. Cell Adh Migr. 2014;8(5):440–451. doi:10.4161/cam.36224

6. Kasoju N, Kripasagari S. New Approach Methodologies (NAMs): Rethinking Preclinical Evaluation of Pharmaceuticals and Medical Devices Beyond Animal Models. In: Vijayakumar Sreelatha H, Patel S, Nagarajan P, eds. Animal Models in Research: Principles and Practice. Springer Nature; 2024:47–76. doi:10.1007/978-981-97-0048-6_4

7. Harriot AD, Ward CW, Kim DH. Microphysiological systems to advance human pathophysiology and translational medicine. Journal of Applied Physiology. 2024;137(5):1494–1501. doi:10.1152/japplphysiol.00087.2024

8. Neeves KB, Onasoga AA, Wufsus AR. The use of microfluidics in hemostasis: clinical diagnostics and biomimetic models of vascular injury. Curr Opin Hematol. 2013;20(5):417–423. doi:10.1097/MOH.0b013e3283642186

9. Gong MM, Lugo-Cintron KM, White BR, Kerr SC, Harari PM, Beebe DJ. Human organotypic lymphatic vessel model elucidates microenvironment-dependent signaling and barrier function. Biomaterials. 2019;214(119225). doi:10.1016/j.biomaterials.2019.119225

10. Hind LE, Ingram PN, Beebe DJ, Huttenlocher A. Interaction with an endothelial lumen increases neutrophil lifetime and motility in response to P aeruginosa. Blood. 2018;132(17):1818–1828. doi:10.1182/blood-2018-05-848465

11. van Dijk CGM, Brandt MM, Poulis N, et al. A new microfluidic model that allows monitoring of complex vascular structures and cell interactions in a 3D biological matrix. Lab Chip. 2020;20(10):1827–1844. doi:10.1039/d0lc00059k

12. Deal H, Byrnes EM, Pandit S, Sheridan A, Brown AC, Daniele M. Injury-on-a-chip for modelling microvascular trauma-induced coagulation. Lab Chip. 2025;25(3):440–453. doi:10.1039/d4lc00471j

13. Jiménez-Torres JA, Peery SL, Sung KE, Beebe DJ. LumeNEXT: A Practical Method to Pattern Luminal Structures in ECM Gels. Adv Healthc Mater. 2016;5(2):198–204. doi:10.1002/adhm.201500608

14. Sholty KA, Kerr SC, Beebe DJ. Lymphatic endothelial cells regulate neutrophil phenotypes and function in a microphysiological model of infection. Sci Rep. 2026;16(1):35829. doi:10.1038/s41598-026-63432-z

15. Abreu-Blanco MT, Watts JJ, Verboon JM, Parkhurst SM. Cytoskeleton responses in wound repair. Cell Mol Life Sci. 2012;69(15):2469–2483. doi:10.1007/s00018-012-0928-2

16. Yang Y, Jamilpour N, Yao B, Dean ZS, Riahi R, Wong PK. Probing Leader Cells in Endothelial Collective Migration by Plasma Lithography Geometric Confinement. Sci Rep. 2016;6(1):22707. doi:10.1038/srep22707

17. Jerka D, Bonowicz K, Piekarska K, et al. Unraveling Endothelial Cell Migration: Insights into Fundamental Forces, Inflammation, Biomaterial Applications, and Tissue Regeneration Strategies. ACS Appl Bio Mater. 2024;7(4):2054–2069. doi:10.1021/acsabm.3c01227

18. Huber AR, Kunkel SL, Todd RF, Weiss SJ. Regulation of transendothelial neutrophil migration by endogenous interleukin-8. Science. 1991;254(5028):99–102. doi:10.1126/science.1718038

19. McDonald B, Pittman K, Menezes GB, et al. Intravascular Danger Signals Guide Neutrophils to Sites of Sterile Inflammation. Science. 2010;330(6002):362–366. doi:10.1126/science.1195491

20. Lehman H, Segal BH. The role of neutrophils in host defense and disease. J Allergy Clin Immunol. 2020;145(6):1535–1544. doi:10.1016/j.jaci.2020.02.038

21. Huber-Lang M, Younkin EM, Sarma JV, et al. Generation of C5a by Phagocytic Cells. The American Journal of Pathology. 2002;161(5):1849–1859. doi:10.1016/S0002-9440(10)64461-6

22. de Oliveira S, Rosowski EE, Huttenlocher A. Neutrophil migration in infection and wound repair: going forward in reverse. Nat Rev Immunol. 2016;16(6):378–391. doi:10.1038/nri.2016.49

23. Felcht M, Luck R, Schering A, et al. Angiopoietin-2 differentially regulates angiogenesis through TIE2 and integrin signaling. J Clin Invest. 2012;122(6):1991–2005. doi:10.1172/JCI58832

24. Akwii RG, Sajib MS, Zahra FT, Mikelis CM. Role of Angiopoietin-2 in Vascular Physiology and Pathophysiology. Cells. 2019;8(5):471. doi:10.3390/cells8050471

25. Brkovic A, Pelletier M, Girard D, Sirois MG. Angiopoietin chemotactic activities on neutrophils are regulated by PI-3K activation. Journal of Leukocyte Biology. 2007;81(4):1093–1101. doi:10.1189/jlb.0906580

26. McDonald B, Kubes P. Cellular and molecular choreography of neutrophil recruitment to sites of sterile inflammation. J Mol Med. 2011;89(11):1079–1088. doi:10.1007/s00109-011-0784-9

27. Jakovija A, Chtanova T. Skin immunity in wound healing and cancer. Front Immunol. 2023;14:1060258. doi:10.3389/fimmu.2023.1060258

28. Xu X, Jackson PL, Tanner S, et al. A Self-Propagating Matrix Metalloprotease-9 (MMP-9) Dependent Cycle of Chronic Neutrophilic Inflammation. PLOS ONE. 2011;6(1):e15781. doi:10.1371/journal.pone.0015781

29. LeBert DC, Squirrell JM, Rindy J, et al. Matrix metalloproteinase 9 modulates collagen matrices and wound repair. Development. 2015;142(12):2136–2146. doi:10.1242/dev.121160

30. Manthe RL, Muro S. ICAM-1-targeted nanocarriers attenuate endothelial release of soluble ICAM-1, an inflammatory regulator. Bioengineering & Translational Medicine. 2017;2(1):109–119. doi:10.1002/btm2.10050

31. Fiore E, Fusco C, Romero P, Stamenkovic I. Matrix metalloproteinase 9 (MMP-9/gelatinase B) proteolytically cleaves ICAM-1 and participates in tumor cell resistance to natural killer cell-mediated cytotoxicity. Oncogene. 2002;21(34):5213–5223. doi:10.1038/sj.onc.1205684

32. Vignarajah M, Wood AJT, Nelmes E, et al. Regulation of ICAM-1 in human neutrophils. J Leukoc Biol. 2024;116(4):901–908. doi:10.1093/jleuko/qiae090

33. Suvorova ES, Gripentrog JM, Miettinen HM. Different Endocytosis Pathways of the C5a Receptor and the N-formyl Peptide Receptor. Traffic. 2005;6(2):100–115. doi:10.1111/j.1600-0854.2004.00256.x

34. van den Berg CW, Tambourgi DV, Clark HW, Hoong SJ, Spiller OB, McGreal EP. Mechanism of Neutrophil Dysfunction: Neutrophil Serine Proteases Cleave and Inactivate the C5a Receptor. J Immunol. 2014;192(4):1787–1795. doi:10.4049/jimmunol.1301920

35. Westman J, Grinstein S, Marques PE. Phagocytosis of Necrotic Debris at Sites of Injury and Inflammation. Front Immunol. 2020;10:3030. doi:10.3389/fimmu.2019.03030

36. Jiménez-Torres JA, Virumbrales-Muñoz M, Sung KE, Lee MH, Abel EJ, Beebe DJ. Patient-specific organotypic blood vessels as an in vitro model for anti-angiogenic drug response testing in renal cell carcinoma. EBioMedicine. 2019;42:408–419. doi:10.1016/j.ebiom.2019.03.026

