## Supplemental Figures for "A three-dimensional vascular microphysiological platform for modeling direct physical injury, endothelial repair and innate immune responses"

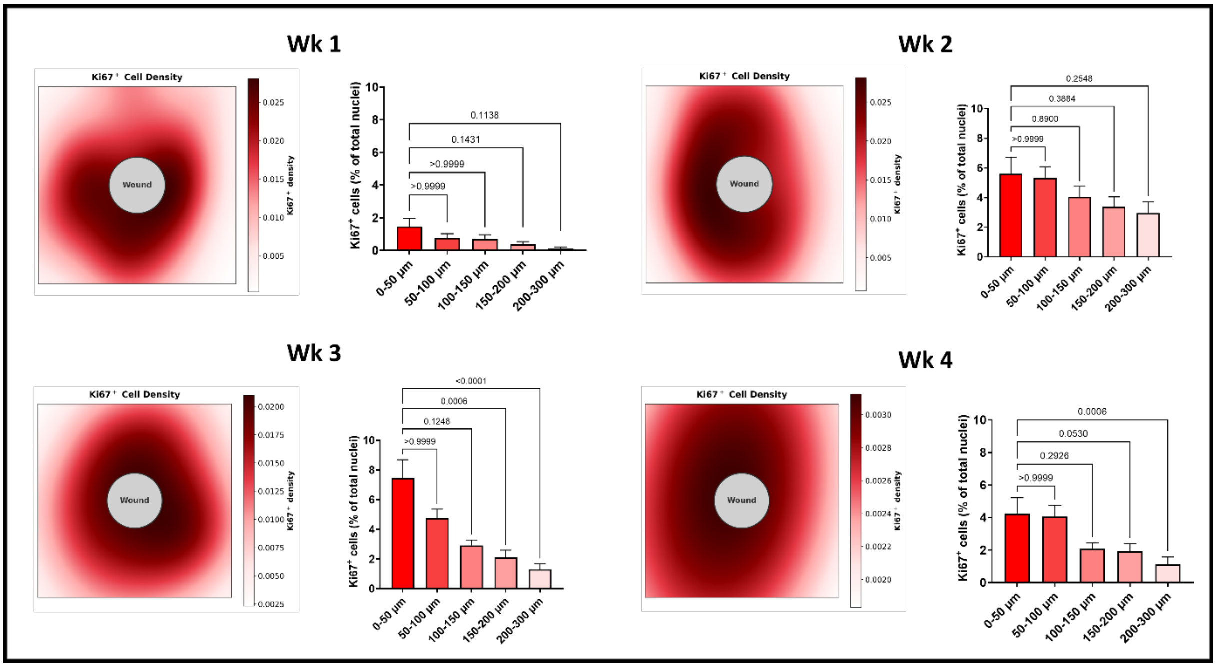



**Figure S1. Spatial distribution of Ki67-positive endothelial cells across four independent experiments.** Kernel density estimation heatmaps showing the distribution of Ki67-positive nuclei relative to the normalized wound center for each independent experiment. The wound region is indicated by the central gray ellipse, and darker red represents greater Ki67-positive cell density. Corresponding bar graphs show the fraction of Ki67-positive nuclei relative to total Hoechst-positive nuclei at increasing distances from the wound edge (0–50, 50–100, 100–150, 150–200 and 200–300 µm). Data are presented as mean ± SEM. Heatmap color scales vary between experiments to accommodate differences in cell density.

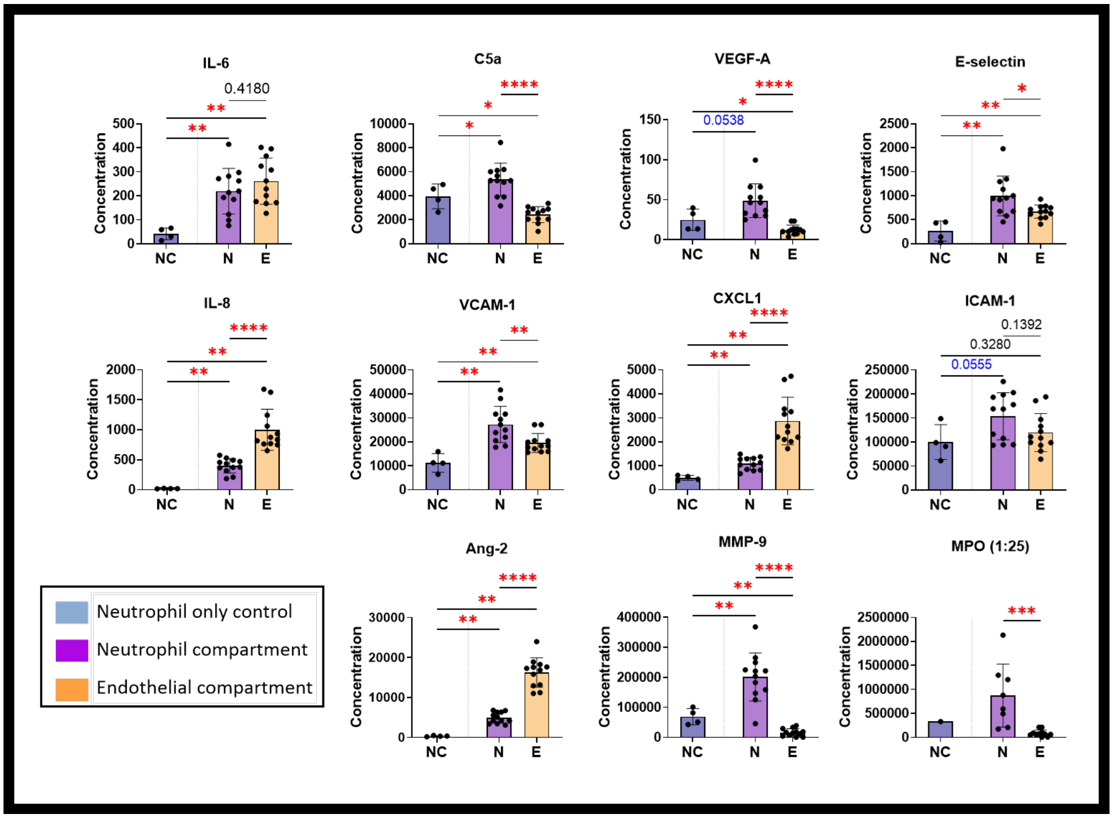


**Figure S2. Compartmental distribution of soluble inflammatory mediators.** Concentrations of IL-6, C5a, VEGF-A, E-selectin, IL-8, VCAM-1, ICAM-1, Ang-2, MMP-9, CXCL1 and MPO measured by MAGPIX. Neutrophil (N) and endothelial (E) compartment concentrations were pooled across four experimental dates (n = 12 per compartment). Neutrophil-only controls (NC), in which the endothelial vessel was omitted, were pooled across four experiments (n = 4). N and E compartments were compared using the Mann-Whitney test. NC was compared separately with the N and E compartments using the Mann-Whitney test. Exact P values are shown for selected comparisons. *$P < 0.05$; **$P < 0.01$; ***$P < 0.001$; ****$P < 0.0001$.

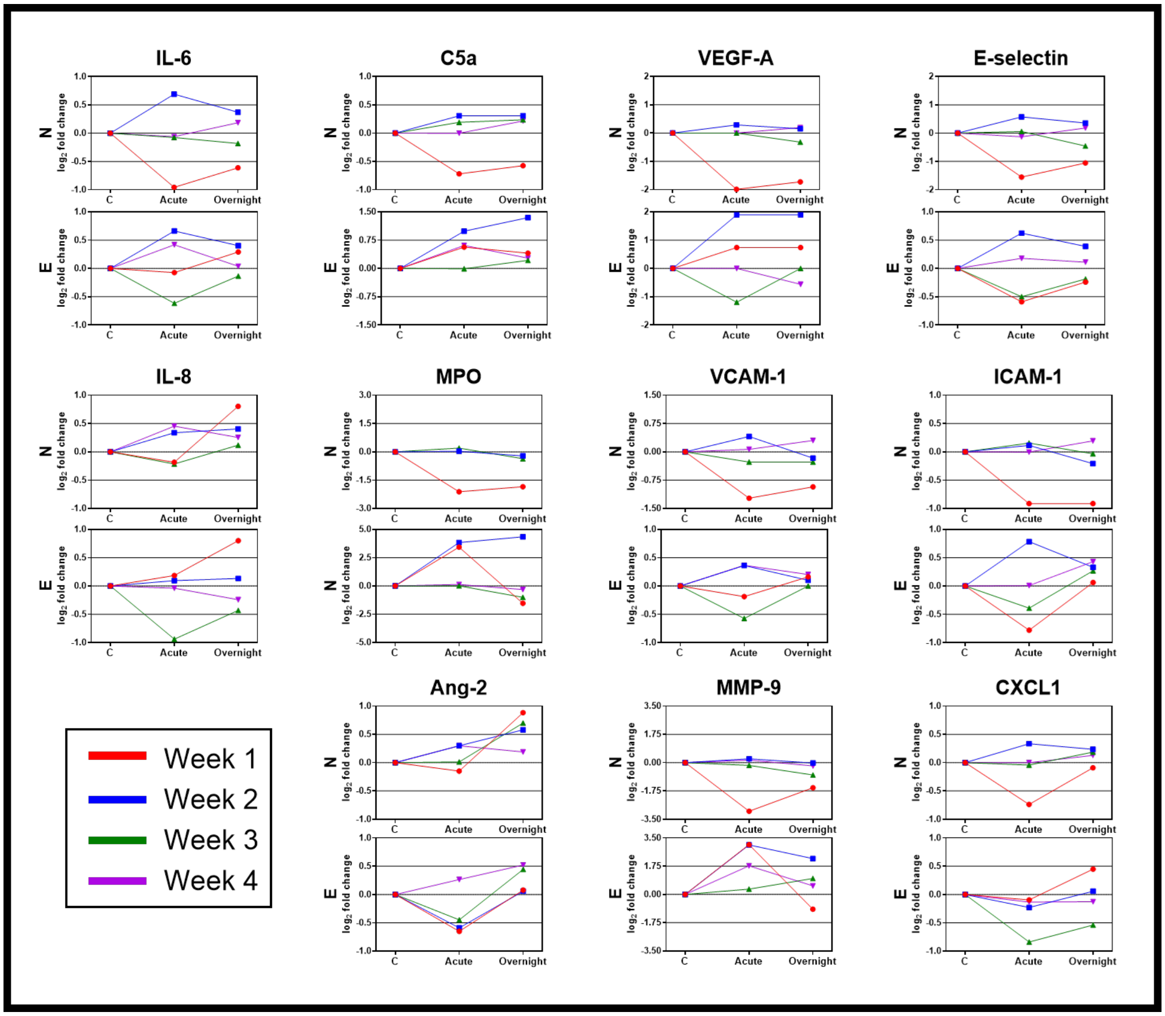


**Figure S3. Greater variability in inflammatory mediator concentrations is observed in acute wounds across experimental dates.** Analyte concentrations across control (C), acute wound (AM) and overnight wound (PM) conditions are shown for four independent experimental dates. Concentrations were normalized to the matched control for each date and are presented as log2 fold change, with control set to 0. For MPO, 25× dilution measurements are shown for up to four experimental dates, with 10× measurements used only when matched 25× controls were unavailable. Lines connect matched conditions, with each color representing an individual experimental date. For each analyte, the upper panel shows the neutrophil compartment (N) and the lower panel shows the endothelial compartment (E). Y-axis ranges were adjusted as needed to accommodate differences in magnitude among analytes.
